# Iliopsoas Contact and Excursion After Virtual Total Hip Arthroplasty in 130 Hips

**DOI:** 10.64898/2026.12.15.774333

**Authors:** Xuzheng Han, Huizhou Yang, Tim N. Board, Casey A. Myers, Paul J. Rullkoetter, Chadd W. Clary

## Abstract

Iliopsoas irritation is a common complication after total hip arthroplasty, but the mechanics of psoas impingement remain incompletely characterized. CT-based finite element models of 130 virtually reconstructed hips from 65 specimens simulated passive extension and gait. Psoas-implant contact was quantified through contact frequency, cumulative contact area, and tendon contact excursion. Associations between psoas contact metrics and anatomic and implant features were evaluated. For a subset of 47 hips experiencing psoas impingement, contact was quantified with alternative femoral stem offsets, comparing standard offset, high offset, and short-neck stems. Psoas-cup contact occurred in 26.9% of hips during extension and 36.2% during gait, compared with 44.6% and 73.8% with psoas-femoral head contact. Among hips with psoas contact, mean gait contact excursions were greater on the cup than the head (8.7 ± 5.5 versus 3.5 ± 1.8 mm). Maximum anterior cup overhang correlated with the likelihood of psoas-cup contact (Spearman’s ρ = 0.47–0.50). During gait, cup contact occurred in 61.3% of hips that had both anteroposterior and mediolateral cup overhang, compared with 14.3% of hips with isolated anteroposterior overhang and 16.7% with isolated mediolateral overhang. Eleven hips had neither anteroposterior or mediolateral cup overhang, and none of these hips’ cups had psoas contact. For hips with psoas contact with the neutral stem configuration, using high-offset stems reduced the cumulative cup contact area (mean difference, −3.5 mm²; Holm-adjusted p = 0.006), and caused a non-significant increase in femoral-head contact area (p = 0.079). These findings indicate psoas-cup contact is more likely when both anteroposterior and mediolateral cup overhang is present, and that using a high-offset stem may reduce the magnitude of this contact. Clinical assessments are necessary to validate these model-based observations and correlations with psoas irritation.

## 1. Introduction

Iliopsoas impingement after total hip arthroplasty (THA) is a recognized cause of persistent groin pain (Chalmers et al., 2017). Anterior acetabular component overhang is associated with symptoms in clinical cohorts (Buller et al., 2021; Park et al., 2023), and an axial CT overhang greater than 4 mm has been proposed as a threshold for symptomatic impingement (Baujard et al., 2024). The iliopsoas passes across the anterior hip to the lesser trochanter (Tatu et al., 2002; Alpert et al., 2009), and its relationship to the pelvis and femoral head changes with hip posture (Yoshio et al., 2002). Arthroplasty alters both the surfaces along this path and the position of the femoral insertion relative to the pelvis. Postoperative interaction therefore depends on implant geometry as well as hip posture (Zumbrunn et al., 2018; Tamaki et al., 2023).

Cup prominence is commonly evaluated relative to the native acetabular margin (Marth et al., 2024). Because the native rim is asymmetric, a hemispherical component does not reproduce its local contour (Maruyama et al., 2001; Vandenbussche et al., 2007). Cup exposure along the iliopsoas path consequently depends on the relationship between native anatomy, component size, and placement. In a three-dimensional CT analysis, the difference between native acetabular and component version was associated with muscle–cup overlap (Park et al., 2016). An anterior hip-center position was also associated with cup protrusion and iliopsoas symptoms (Kobayashi et al., 2023). These findings support assessment relative to the native joint, but geometric prominence alone does not describe when contact occurs or how tissue moves over the component.

The femoral reconstruction may further modify this interaction by changing the surface around which the iliopsoas wraps and the position of its distal attachment at the lesser trochanter. A computational comparison of conventional and resurfacing reconstructions with different head diameters showed changes in iliopsoas wrapping and flexion moment arms (Audenaert et al., 2019). In a cadaveric THA study, stem anteversion and femoral offset influenced iliopsoas surface pressure over the anterior pelvic wall and cup edge (Tamaki et al., 2023). Assessment of postoperative iliopsoas mechanics therefore requires consideration of both acetabular and femoral components.

Computational models provide a means of examining these relationships during motion. Subject-specific finite element models have been used to evaluate iliopsoas impingement with dual-mobility implants (Zumbrunn et al., 2018), while discrete-element models have examined wrapping and flexion moment arms after arthroplasty (Audenaert et al., 2019). Virtual-population simulations related femoral morphology to peak tendon velocity (Audenaert et al., 2020), and a shortest-path model differentiated symptomatic and asymptomatic THAs using modeled iliopsoas path changes in supine and standing positions (Hardwick-Morris et al., 2023). These approaches describe aspects of implant–tissue interaction, but distributed contact and tendon contact excursion across the cup, femoral-head, and stem interfaces remain incompletely characterized during common activities of daily living and with variations in pelvic anatomy.

This study integrated CT-based iliopsoas modeling with virtual THA in 130 reconstructed hips. The objectives were to (1) quantify contact area and excursion at the pelvic and implant interfaces during extension and gait, (2) identify associated native anatomical and reconstructed implant features, (3) compare cup contact according to regional anteroposterior (AP) and mediolateral (ML) overhang, and (4) compare cup and femoral-head contact area and excursion among standard, high offset, and short-neck stem configurations. We hypothesized that anterior cup overhang would be associated with more frequent cup contact and greater cumulative contact area. We further hypothesized that native morphology and reconstructed implant geometry would be associated with cup and femoral-head contact area and excursion.

## 2. Methods

### 2.1 Study cohort and model reconstruction

This computational study included 65 specimens from a CT database (130 hips without prior hip surgery or osteoporosis; 43 males and 22 females; age, 73.6 ± 10.0 years; height, 172.2 ± 8.0 cm; weight, 66.0 ± 14.9 kg). Bone reconstruction, anatomical coordinate systems, landmark identification, and musculotendinous geometry were adopted from our previous native-hip study (Han et al., 2026a).

Acetabular components were virtually implanted using the previously established best-fit alignment algorithm (Han et al., 2026b), with updated inclination (27–47°) and anteversion (18– 38°) ranges based on the modern safe zone proposed by Hevesi et al. (2022). All other fit criteria were retained, and the alignment that minimized cup-center deviation from the native hip center was selected.

Standard collarless CORAIL stems (DePuy Synthes, Warsaw, IN, USA) were virtually implanted using a previously published algorithm (Yang et al., 2026). Among stem sizes with at least ten valid alignments, the largest size with a feasible head-center region within 5 mm of the native head center was selected. Otherwise, the closest achievable head-center restoration was prioritized. Modular head offset was selected based on the proximity of its feasible head-center region boundary to the native head center, followed by stem alignment optimization to minimize head-center deviation. A 45° frontal-plane femoral neck osteotomy was applied.

Cups of 48 or 50 mm were paired with 32-mm femoral heads, whereas larger cups were paired with 36-mm heads. Corresponding neutral ALTRX liners (DePuy Synthes) were included for visualization only. The implanted femur and pelvis were virtually assembled by aligning the prosthetic head and liner centers.

### 2.2 Finite element representation and initialization

The finite element formulation, muscle attachment definitions, and regional material properties followed our previously established methods (Han et al., 2026a). The iliopsoas was discretized using reduced-integration hexahedral elements (C3D8R), with five elements through the thickness and enhanced hourglass control. Regional passive mechanical behavior was represented using Mooney–Rivlin hyperelastic material models with a Poisson’s ratio of 0.475. Bones and implants were represented by rigid triangular surface elements (R3D3), with muscle attachment nodes coupled to the corresponding rigid body reference frames. Frictionless penalty contact was defined separately between the iliopsoas tendon and the pelvis, acetabular cup, femoral head, and stem. Contact with the native femur was excluded.

Muscle pre-positioning was modified to accommodate changes in hip geometry following prosthetic reduction. With the hip fixed at 30° of flexion, the muscle was initially positioned 50 mm anterior to the bones. The distal tendon was repositioned to its attachment at the lesser trochanter using a specimen-specific translation that accounted for changes in the retained distal cross-section. Both muscle attachments were subsequently translated toward the bones under contact. The resulting deformed geometry was used to initialize the motion analysis without transferring residual stresses generated during pre-positioning.

### 2.3 Prescribed hip motion

Simulations used Abaqus/Explicit (SIMULIA, Providence, RI, USA), with the pelvis fixed and hip translations constrained. Extension from 30° flexion to neutral was smoothly applied over 2 seconds, followed by a pause of 2.5 seconds and a transition to the initial gait pose over 3 seconds (Fig. 2). Gait was prescribed from the HIP98 HSRWN0 average of normal-walking trials from one patient (Bergmann et al., 2001). Thigh orientations from the dataset were resolved into femur flexion, adduction, and internal-rotation coordinates using the model’s x–y–z rotation order, with the chirality mirrored for left hips. The 201 source poses were resampled from a 1.0 second to a 2.0 second cycle. Prescribed femur rotations ranged from 8.8° extension to 29.8° flexion, 9.3° abduction to 7.1° adduction, and 19.0° external to 1.2° internal rotation. No joint forces or active muscle contractions were applied. Each analyzed motion lasted 2.0 seconds, with output sampled every 0.05 seconds, resulting in 41 frames for each movement.

**Fig. 1.**
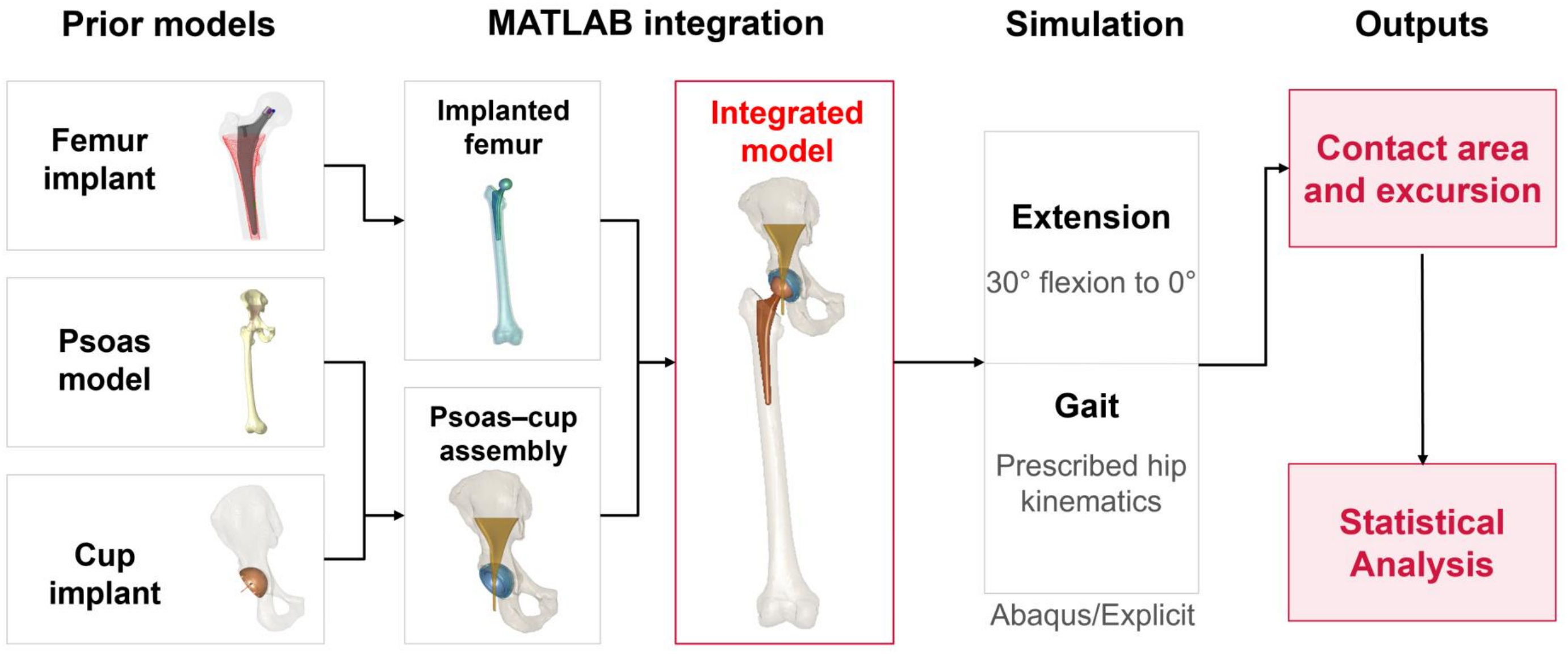
Computational workflow integrating the femoral implantation, native iliopsoas, and acetabular implantation models. The assemblies were combined in MATLAB and analyzed using Abaqus/Explicit during extension from 30° flexion to neutral and during prescribed gait. Contact area and musculotendinous excursion were subsequently quantified for statistical analysis.

**Fig. 2.**
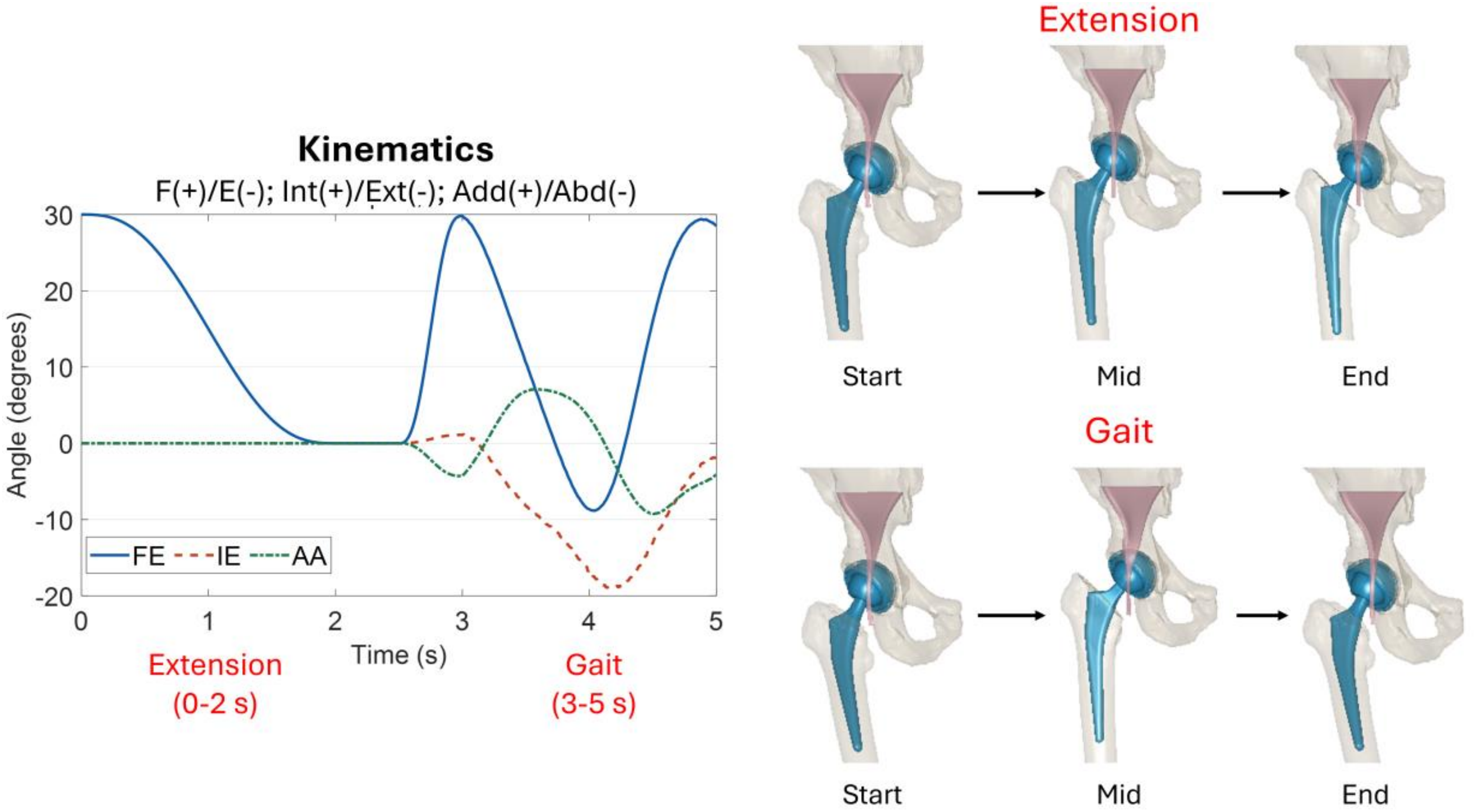
Prescribed hip kinematics and representative model configurations. Left: flexion–extension (FE), internal–external rotation (IE), and adduction–abduction (AA) throughout the simulation. Positive angles indicate flexion, internal rotation, and adduction. Extension occupied 0–2 s, followed by a neutral hold and transition to gait at 3–5 s. Right: configurations at the start, midpoint, and end of extension (upper row) and gait (lower row).

### 2.4 Contact area and musculotendinous excursion

Nodal contact pressure and deformed coordinates were extracted using Abaqus Python and processed in MATLAB (MathWorks, Natick, MA, USA). Contact-pair outputs assigned muscle contact to the pelvis, acetabular cup, femoral head, or femoral stem. Each bone or implant footprint was calculated from the nodal pressures recorded on that surface. A vertex was active when its contact-pressure magnitude exceeded 0 MPa. Instantaneous contact area was

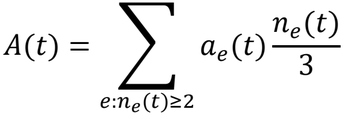

where *a_e_(t)* is the triangular element area and *n_e_(t)* is its number of active vertices. Thus, triangles with two contacting vertices contributed two-thirds of their area, triangles with three contacting vertices contributed their full area, and triangles with zero or one contacting vertex contributed no area.

Cumulative contact area used the union of nodes contacted at any frame during the motion. The same vertex rule was applied using triangular element areas from the simulation’s initial frame, counting each contacted node identity once. This measured the nonduplicated contact footprint. Peak instantaneous area and a binary contact occurrence were also recorded.

Musculotendinous excursion was quantified using the previously established surface-based tracking method (Han et al., 2026a). For moving implants, muscle displacement was expressed relative to implant rigid-body motion. Total travel and absolute ML, AP, and superoinferior (SI) components were accumulated relative to the pelvis anatomic coordinate system. The surface node with greatest total excursion supplied all four reported values.

### 2.5 Anatomical and implant measurements

Native anatomical and reconstructed implant measurements are defined in Table 1. All measurements of reconstructed hip geometry were performed in the neutral alignment. Left hips were reflected into a common right-hip orientation, with positive ML, AP, and SI directions corresponding to lateral, anterior, and superior, respectively. Scalar femoral offset was the perpendicular distance from the head center to the shaft axis after projection into the coronal plane. For directional analysis, native and implanted femoral offset vectors extended from the respective head centers to their closest points on the native shaft axis in three dimensions. Femoral offset-vector change was calculated as the implanted vector minus the native vector. Cup-center displacement was the vector from the native hip center to the implanted cup center. A combined global femoral–acetabular vector change was calculated by adding these two change vectors component by component for each hip. When reported, total three-dimensional change was the Euclidean magnitude of each hip’s change vector, rather than the signed difference between offset lengths.

**Table 1.** Principal anatomical and implant feature families.

| **Category** | **Feature** | **Definition** | **Unit** |
|---|---|---|---|
| Native anatomy | Acetabular depth | Native acetabular depth. | mm |
| Native anatomy | Acetabular orientation | Native rim-plane version and inclination, converted to radiographic angles. | ° |
| Native anatomy | Femoral orientation | Native transverse neck version and coronal neck-to-shaft angle. | ° |
| Native anatomy | AIIS and lesser-trochanter positions | ML/AP/SI coordinates relative to the native head center. | mm |
| Cup orientation | Angles and changes | Radiographic version and inclination, and their implanted-minus-native changes. | ° |
| Stem-neck orientation | Angles and changes | Transverse neck version and coronal neck angle relative to the native shaft, and their implanted-minus-native changes. | ° |
| Sizing | Diameters and differences | Native sphere-fit head, prosthetic-head and cup diameters. Differences: prosthetic head minus native head, and cup minus native head. | mm |
| Femoral offset | Lengths and scalar changes | Perpendicular head-to-shaft distances in the coronal plane or 3D. Scalar change is implanted minus native length. | mm |
| Femoral offset vector | ML/AP/SI change | Implanted minus native perpendicular head-to-shaft vector, evaluated before assembly translation. | mm |
| Cup-center position | ML/AP/SI displacement | Cup center minus native hip center. ML is the signed acetabular-offset change. | mm |
| Coronal global offset | Scalar change | Coronal femoral-offset length change plus ML cup-center displacement. | mm |
| Combined geometry | Femoral–acetabular vector change | Componentwise sum of femoral offset-vector change and cup-center displacement. | mm |
| Regional overhang | Maximum, mean and area | Positive AP/anterior or ML/lateral cup–rim separation at matched heights in 2–4 o’clock. Mean includes zeros and is area-weighted. Area sums positive faces. | mm, mm<sup>2</sup> |

Regional overhang was measured along the AP and ML axes within the anterior 2–4 o’clock sector, with 12 o’clock superior and 3 o’clock anterior relative to the native rim plane. The native acetabular rim segments in this sector were projected into the sagittal and frontal planes. At each outer-cup element centroid’s SI height, intersections with the projected rim were identified. The most anterior and most lateral intersections independently defined the AP and ML reference margins. Positive overhang was the centroid’s anterior or lateral separation from the corresponding margin and negative separations were set to zero. Hips were classified as overhanging in neither direction, AP only, ML only, or both AP and ML according to whether each regional maximum exceeded a numerical tolerance of 10⁻⁶ mm. Additional signed axial and sagittal cup-prominence measures were calculated using a central-plane mesh adaptation of Ueno et al. (2018). Axial prominence was the ML coordinate difference between the anterior cup lip and the selected anterior bone contour, and sagittal prominence was the corresponding AP difference.

### 2.6 Femoral offset comparisons

All 47 hips from 33 specimens with cup contact during gait with the standard stem offset were included in the subsequent analysis. Each hip was compared using the standard (135Std), high-offset (135KHO) and short-neck (135SN) stem geometries based on Kobayashi et al. (2022). Relative to standard offset, the high offset increased M-L offset by 7 mm without changing height, whereas the short-neck stem reduced both S-I and M-L offsets by 5 mm. Changes were applied perpendicular to and along the stem shaft within the local stem–neck plane, retaining nominal 135° neck inclination. The femur and distal tendon attachment were translated to maintain head–cup concentricity. Cup, head, and pelvis geometry and the prescribed gait kinematics were retained for the subsequent simulation.

### 2.7 Statistical analysis

Contact occurrence was reported among all 130 hips. Interface-specific summaries included contacting hips, with area expressed as mean and 95% confidence intervals (CIs) from hip-level standard errors and excursion as mean ± standard deviation (SD). Spearman analyses and overhang analyses retained zero-contact hips. Exploratory design comparisons included the 47 hips with cup contact during gait in the standard configuration, retaining the same hips across all designs. Statistical significance was defined as a Benjamini–Hochberg-adjusted q-value ≤ 0.05 for correlation and overhang analyses and a Holm-adjusted p-value ≤ 0.05 for design comparisons.

## 3. Results

### 3.1 Changes in reconstructed hip geometry

Mean three-dimensional magnitudes were 3.3 ± 1.6 mm for the femoral offset-vector change, 3.5 ± 2.9 mm for cup-center displacement, and 6.0 ± 3.0 mm for the combined femoral-acetabular vector change (medially and superiorly). The largest mean component of reconstructed geometry change was along the ML axis (Fig. 3). Mean femoral offset-vector changes were −2.4 ± 1.9 mm in ML, 0.3 ± 2.0 mm in AP, and 0.3 ± 0.3 mm in SI. The cup center was positioned 2.2 ± 2.3 mm medially, 0.8 ± 1.9 mm posteriorly, and 1.5 ± 1.9 mm superiorly relative to the native hip center. Adding the femoral offset-vector change and cup-center displacement gave combined changes of −4.6 ± 2.9 mm in ML, −0.5 ± 2.8 mm in AP, and 1.8 ± 1.9 mm in SI.

**Fig. 3.**
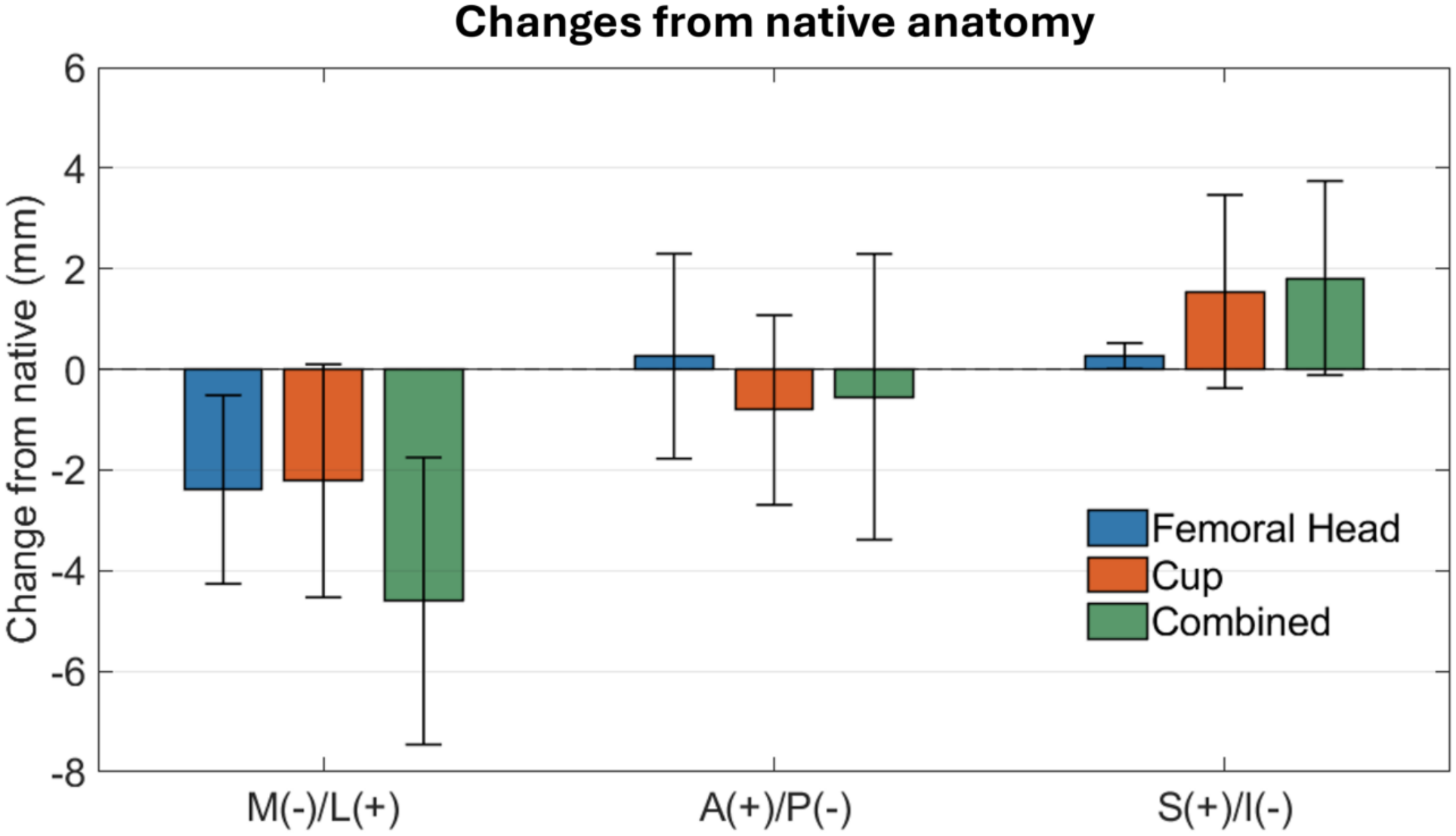
Directional changes in reconstructed hip geometry relative to native anatomy across 130 hips. Bars and error bars indicate means and standard deviations. “Femoral Head” denotes the change in the head-to-shaft offset vector, “Cup” denotes cup-center displacement, and “Combined” denotes their sum. Positive values indicate lateral, anterior, and superior changes in the common right-hip coordinate system.

### 3.2 Contact patterns and area

On the iliopubic eminence, the mean instantaneous contact area reached 120.7 mm² (95% CI, 110.0–131.3) at the end of extension and 151.7 mm² (138.9–164.6) at 52.5% of gait. For the cup and femoral head, mean instantaneous contact area among contacting hips increased toward the end of extension (Fig. 4). The mean instantaneous psoas–cup contact area reached a maximum of 5.3 mm² (95% CI, 4.1–6.5) at 97.5% of extension. The corresponding psoas–femoral-head contact area reached 7.9 mm² (95% CI, 7.0–8.8) at the end of extension. During gait, the mean instantaneous psoas–cup contact area peaked at 5.6 mm² (95% CI, 3.9–7.2) at 55.0% of the cycle. The corresponding psoas–femoral-head contact area peaked at 9.6 mm² (95% CI, 8.7– 10.5) at 52.5% of the cycle. Head contact area subsequently declined to approximately zero at the end of gait, whereas mean cup contact area remained at 1.2 mm² (95% CI, 0.4–2.0).

**Fig. 4.**
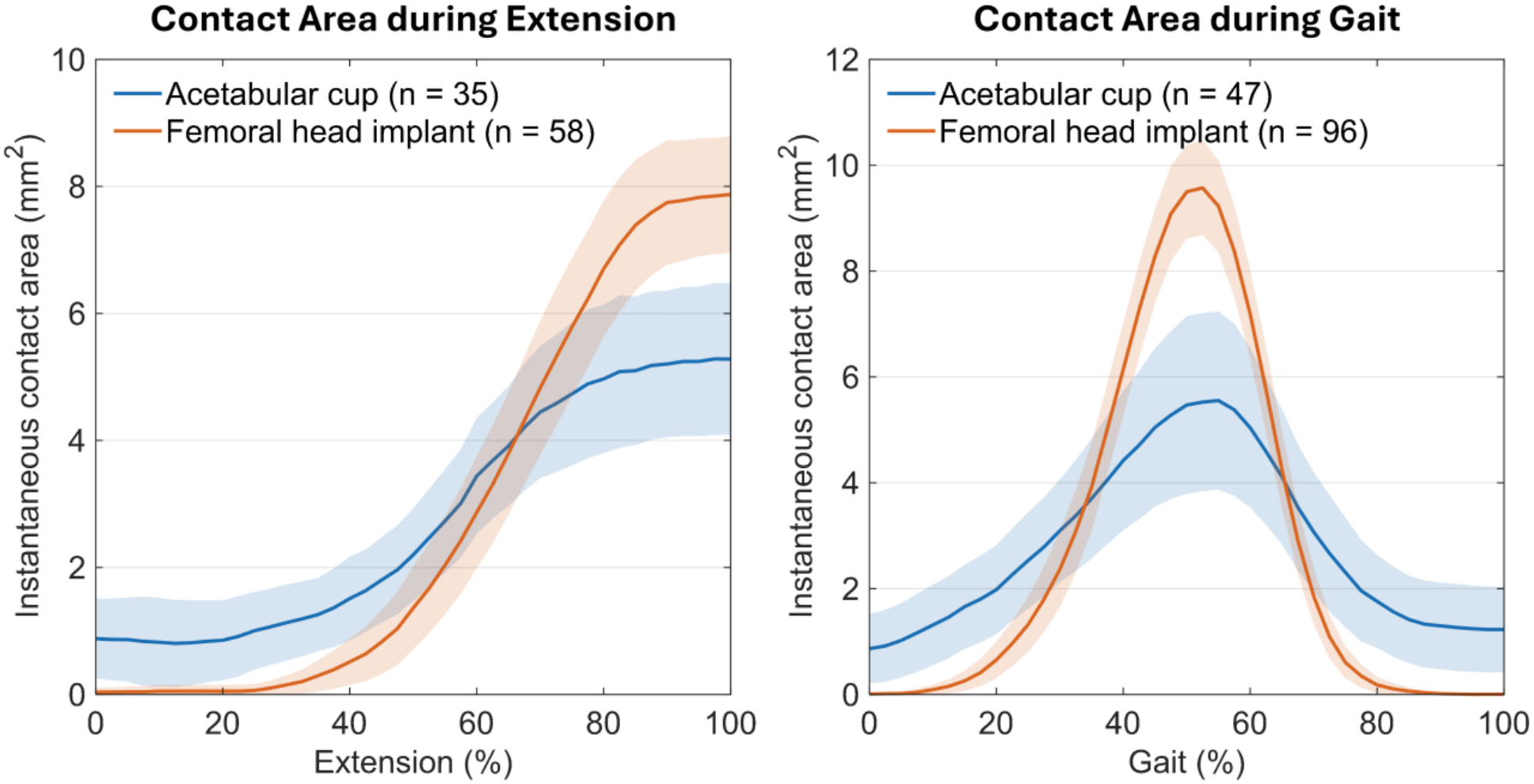
Instantaneous iliopsoas contact area on the acetabular cup and femoral head during extension (left) and gait (right). Curves represent means and shaded bands indicate pointwise 95% confidence intervals among hips with contact at the corresponding interface during each motion. Extension included 35 cup-contacting and 58 head-contacting hips, and gait included 47 and 96, respectively.

Contact with the retained native acetabulum occurred in all 130 hips during both motions (Fig. 5). Cup contact occurred in 35 hips (26.9%) during extension and 47 hips (36.2%) during gait. Femoral-head contact was more frequent, occurring in 58 hips (44.6%) during extension and 96 hips (73.8%) during gait. Stem contact was uncommon, occurring in only one hip (0.8%) during extension and four hips (3.1%) during gait.

**Fig. 5.**
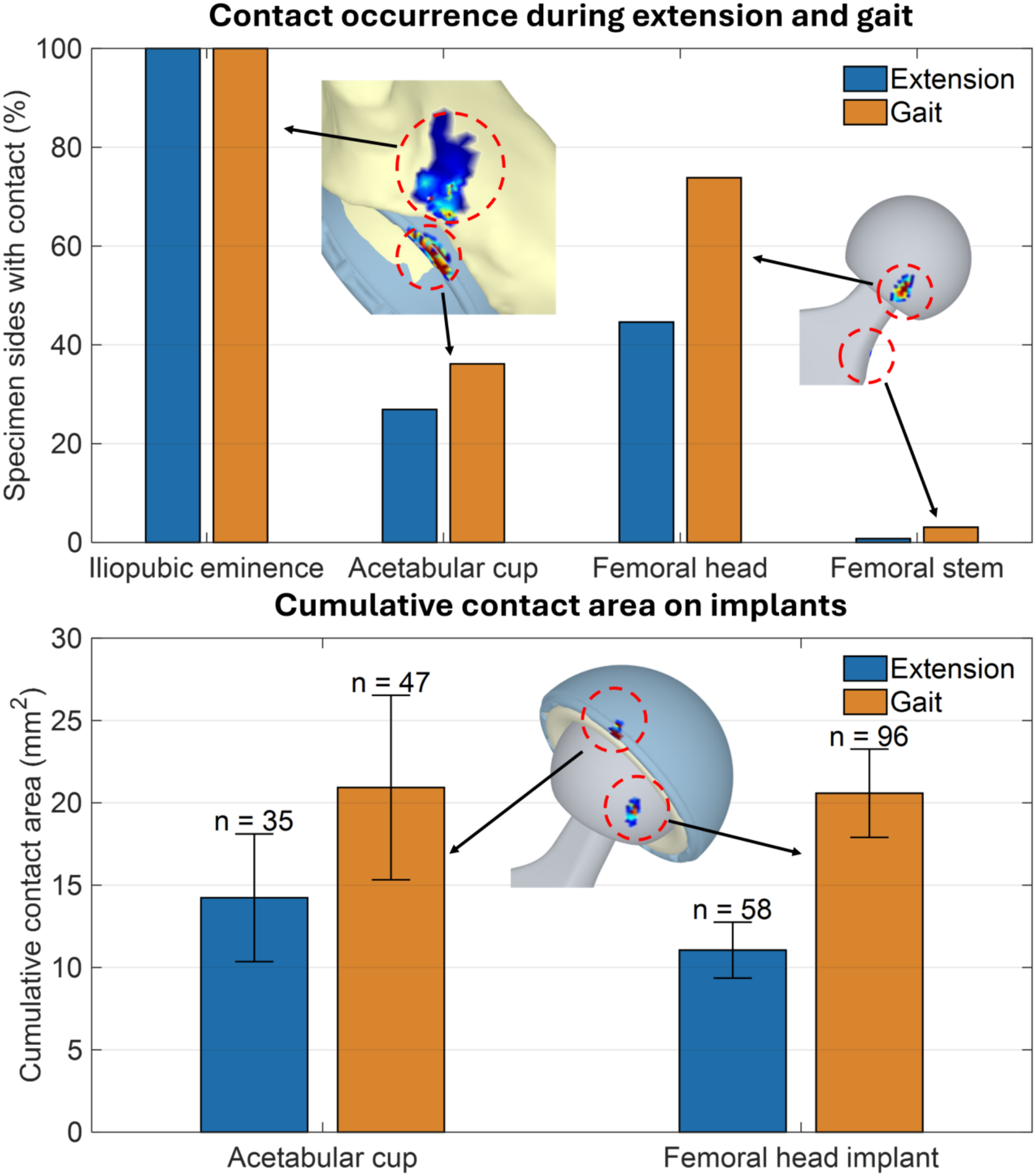
Iliopsoas contact occurrence and cumulative contact area during extension and gait. Upper panel: percentage of all 130 hips with contact at each interface. The pelvic category labelled “iliopubic eminence” represents the retained pelvic surface below the anterior inferior iliac spine level. Lower panel: mean cumulative cup and head contact areas with 95% confidence intervals among contacting hips, with sample sizes shown above the bars. Insets illustrate representative contact locations highlighted by dashed circles.

Mean cumulative contact area on the iliopubic eminence was 191.7 mm² (95% CI, 177.4–205.9) during extension and 268.1 mm² (250.8–285.4) during gait. Among contacting hips, mean cumulative cup contact area was 14.2 mm² (95% CI, 10.4–18.1) during extension and 20.9 mm² (15.3–26.5) during gait. Corresponding head contact areas were 11.1 mm² (9.4–12.8) and 20.6 mm² (17.9–23.3) (Fig. 5). The few hips with stem contact had small contact footprints: 4.0 mm² during extension and 1.9–6.8 mm² during gait.

### 3.3 Musculotendinous excursion

For the iliopubic eminence, total excursion averaged 9.3 ± 1.6 mm during extension and 20.4 ± 3.7 mm during gait. The SI component was largest, at 8.3 ± 1.4 mm and 18.3 ± 3.7 mm, respectively. Total excursion among hips with cup contact averaged 6.1 ± 3.4 mm during extension and 8.7 ± 5.5 mm during gait (Fig. 6). The SI component was largest, averaging 4.7 ± 2.6 mm and 6.8 ± 4.7 mm, respectively. Corresponding ML components were 2.6 ± 1.8 mm and 3.7 ± 2.7 mm, and AP components were 1.9 ± 1.2 mm and 2.3 ± 1.7 mm.

**Fig. 6.**
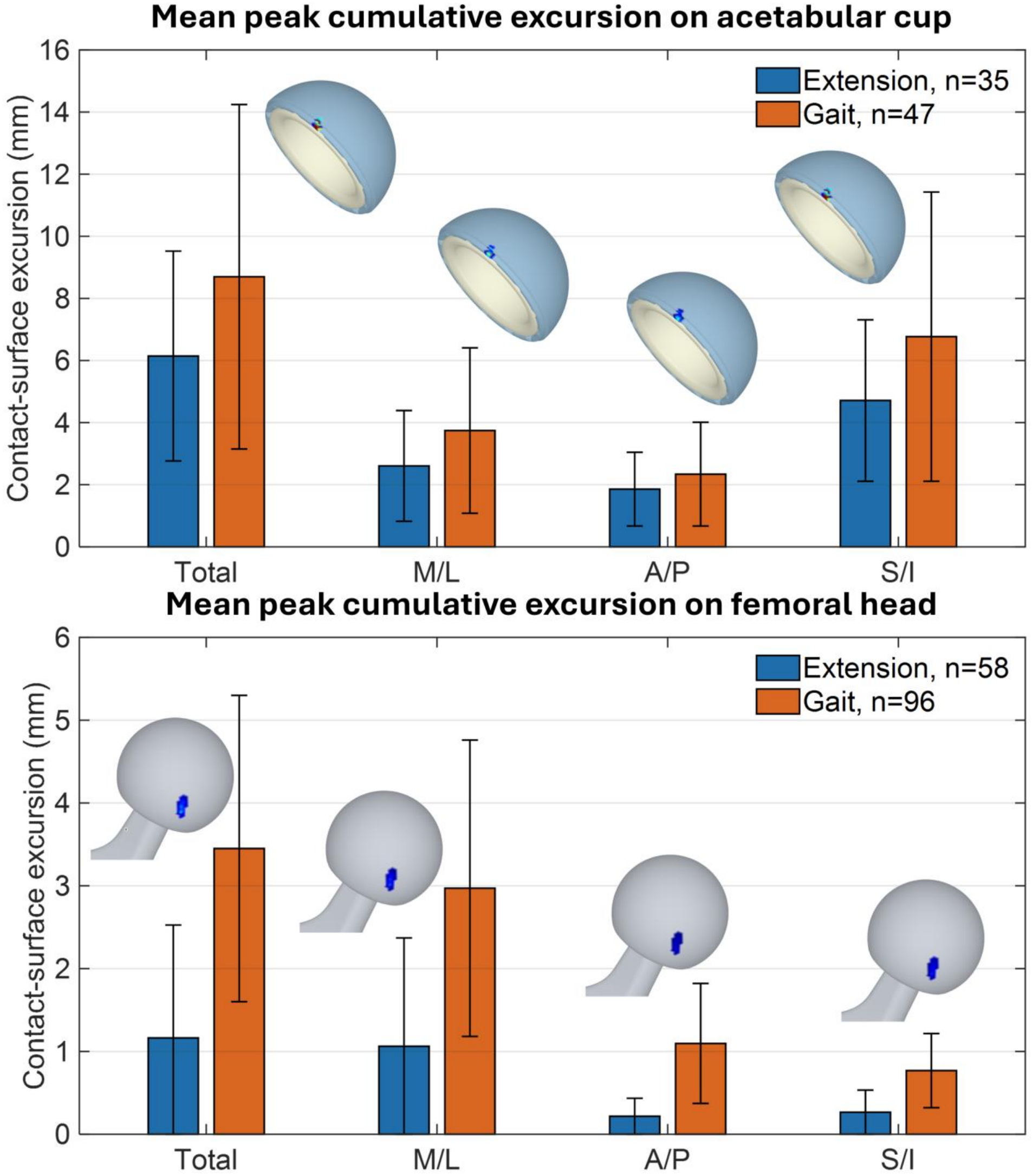
Musculotendinous excursion relative to the acetabular cup (upper panel) and femoral head (lower panel). Bars and error bars indicate means and standard deviations among contacting hips, with sample sizes shown in the legends. For each hip, total excursion was the greatest accumulated muscle travel associated with a contact-surface node. ML, AP, and SI values are accumulated absolute directional components at that same node in neutral coordinates. Insets illustrate representative spatial excursion patterns. ML, mediolateral. AP, anteroposterior. SI, superoinferior.

Muscle excursion over the femoral head was lower than over the cup. Total excursion averaged 1.2 ± 1.4 mm during extension and 3.4 ± 1.8 mm during gait. ML travel accounted for the largest component, at 1.1 ± 1.3 mm and 3.0 ± 1.8 mm, respectively. AP travel averaged 0.2 ± 0.2 mm during extension and 1.1 ± 0.7 mm during gait, while SI travel averaged 0.3 ± 0.3 mm and 0.8 ± 0.4 mm.

### 3.4 Associations with anatomical and implant features

Spearman analyses included all 130 hips, including those without contact. Among the selected cup features, maximum anterior overhang showed the strongest associations with cumulative area, peak instantaneous area, and total contact excursion (Fig. 7). Coefficients ranged from 0.47 to 0.48 during extension and from 0.47 to 0.50 during gait. All six associations remained significant after multiple-comparison correction (q < 0.002). The difference between the cup diameter and native femoral-head diameter, stem-neck version, and stem-neck inclination were positively associated with these outcomes (ρ = 0.25–0.39). Smaller implanted coronal femoral offsets were associated with greater cup contact area and excursion (ρ = −0.38 to −0.34). A more medial AIIS position was also associated with greater cup contact area and excursion (ρ = −0.39 to −0.37). Cup version change was negatively associated with all three gait outcomes (ρ = −0.33 to −0.31), while its extension associations did not remain significant after correction (q = 0.067– 0.109).

**Fig. 7.**
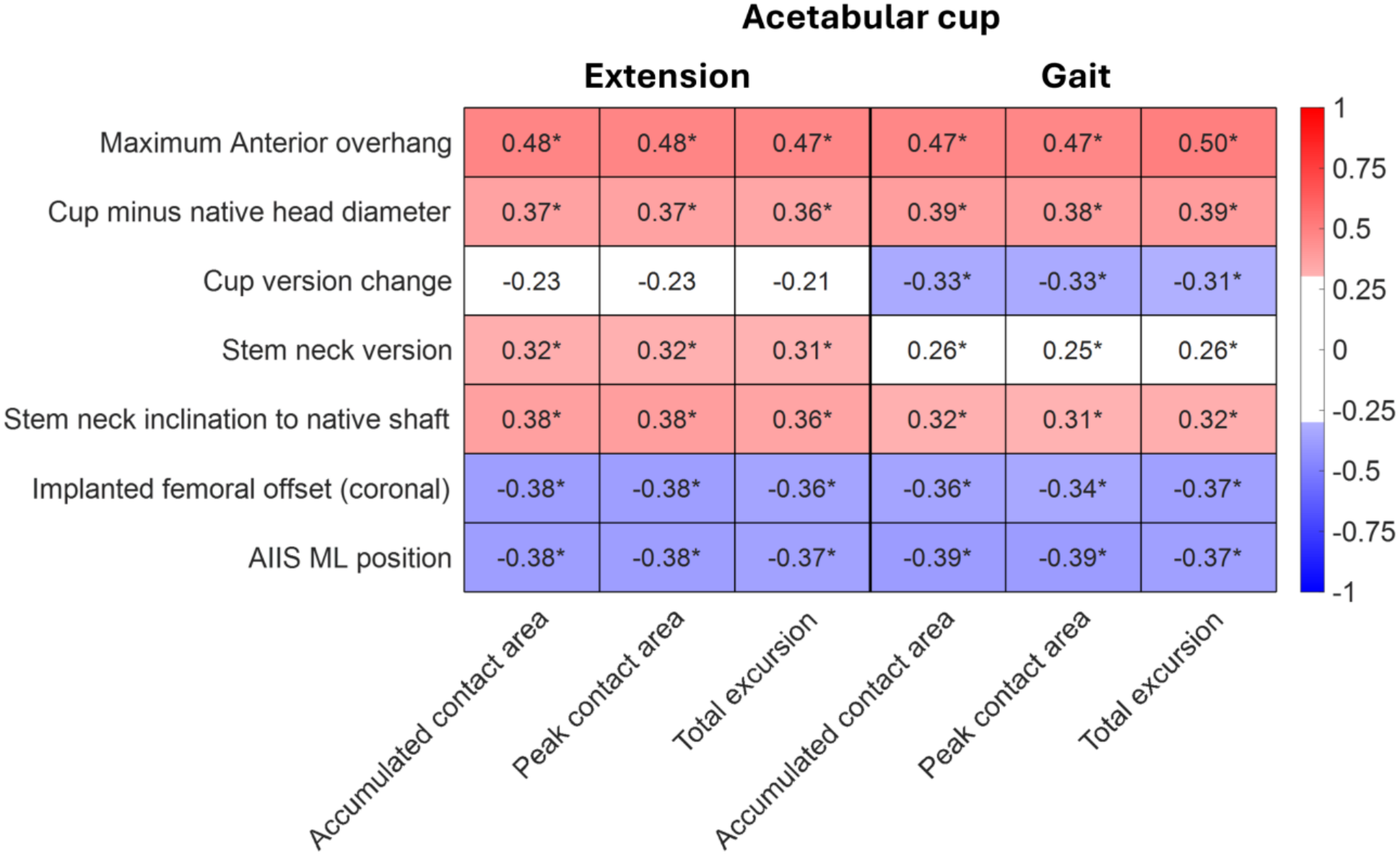
Spearman correlations between selected anatomical and implant features and cup contact outcomes during extension and gait. All 130 hips were included, retaining zero-contact outcomes. Cell values are Spearman’s ρ. Red and blue indicate positive and negative associations, with white for |ρ| ≤ 0.30. Asterisks indicate Benjamini–Hochberg-adjusted q ≤ 0.05 across the full analysis family. Maximum anterior overhang was measured within the 2–4-o’clock sector. AIIS, anterior inferior iliac spine. ML, mediolateral.

For the femoral head, the head-diameter difference (prosthetic minus native) showed some of the strongest selected associations (ρ = 0.45–0.52). Less negative differences, indicating prosthetic heads closer to native size were associated with greater femoral-head contact area and excursion. A more posterior AIIS position was associated with greater femoral-head contact area and excursion (ρ = −0.50 to −0.46) (Fig. 8). Cup anteversion showed positive associations (ρ = 0.39– 0.45), acetabular depth showed negative associations (ρ = −0.39 to −0.28), and a more superior lesser-trochanter position was associated with greater femoral-head contact area and excursion (ρ = 0.27–0.40). All displayed head associations remained significant after correction (q ≤ 0.021).

**Fig. 8.**
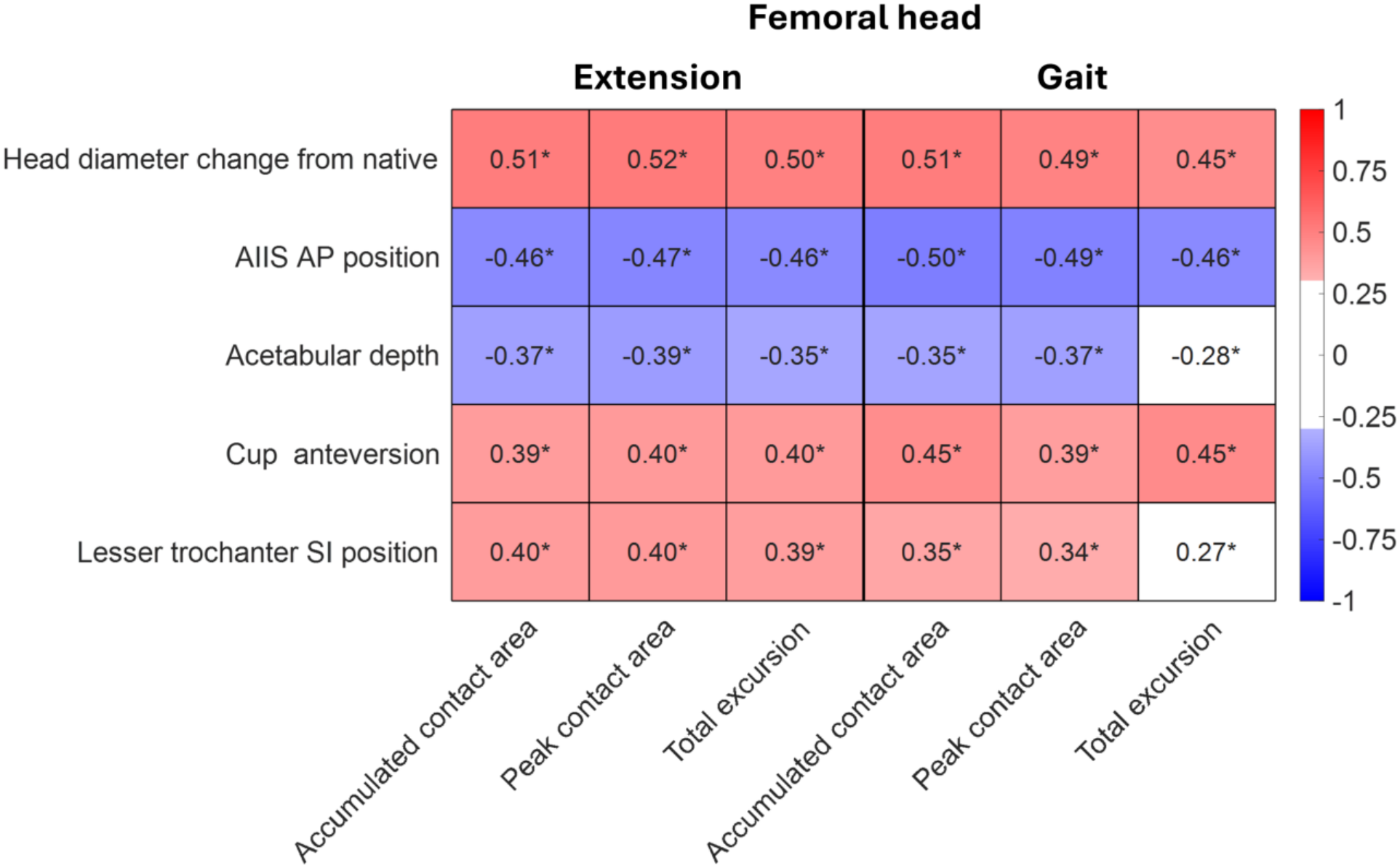
Spearman correlations between selected anatomical and implant features and femoral-head contact outcomes during extension and gait. All 130 hips were included, retaining zero-contact outcomes. Cell values are Spearman’s ρ. Red and blue indicate positive and negative associations, with white for |ρ| ≤ 0.30. Asterisks indicate Benjamini–Hochberg-adjusted q ≤ 0.05 across the full analysis. Head-diameter change is prosthetic minus native diameter. Landmark coordinates are relative to the native head center. AIIS, anterior inferior iliac spine. AP, anteroposterior. SI, superoinferior.

### 3.5 Cup contact according to AP and ML overhang

Eleven hips had no cup overhang, 21 had anterior overhang only, 36 had lateral overhang only, and 62 had both anterior and lateral overhang. During gait, cup contact occurred in 0/11 (0%), 3/21 (14.3%), 6/36 (16.7%), and 38/62 hips (61.3%) in each category, respectively (Fig. 9). Thus, all 47 contacting hips had overhang in at least one direction.

**Fig. 9.**
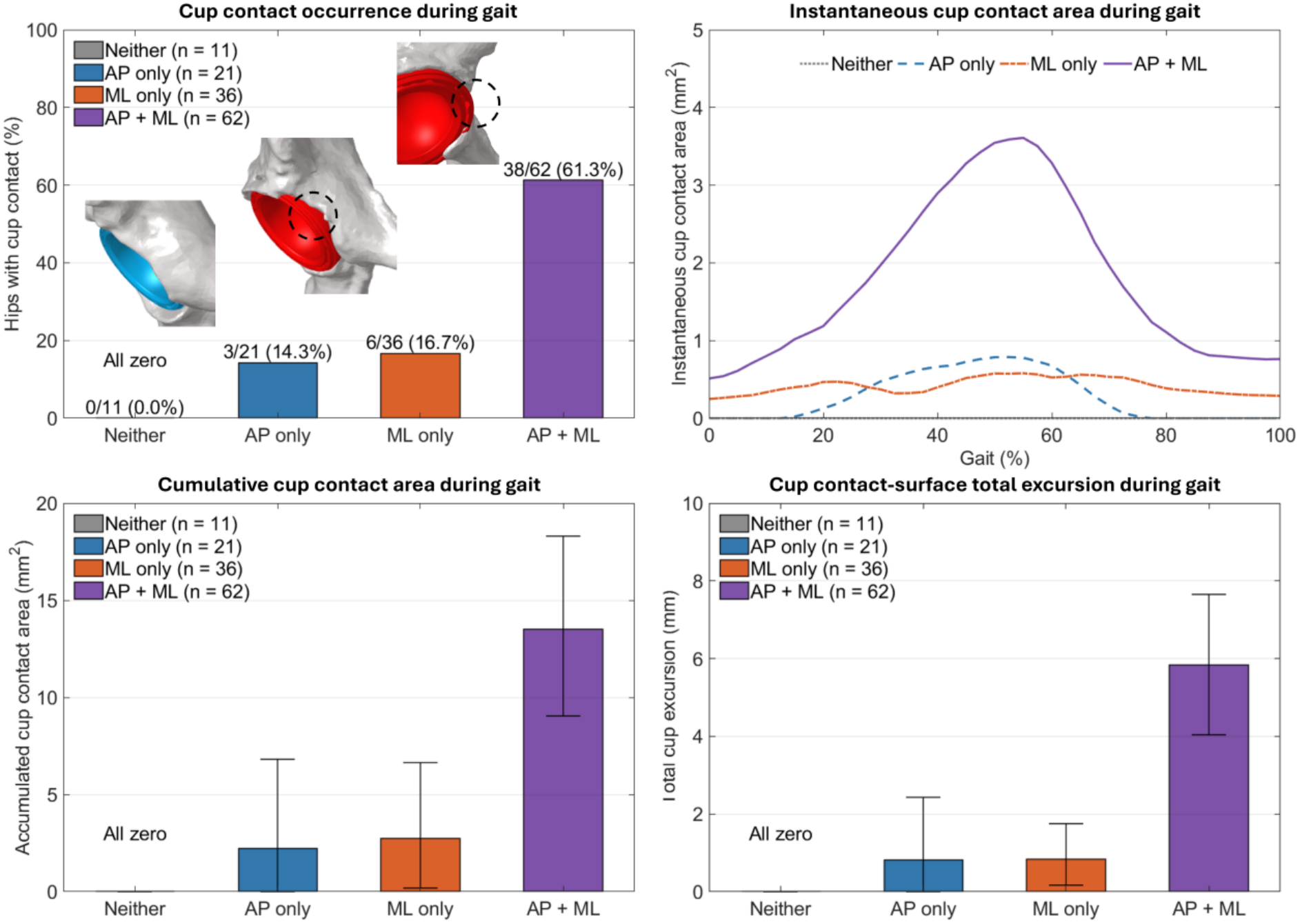
Cup contact during gait according to regional AP and ML overhang within the evaluated anterior 2–4-o’clock sector. Gray denotes neither (n = 11), blue AP only (n = 21), orange ML only (n = 36), and purple both AP and ML (n = 62). Panels show contact occurrence (upper left), smoothed mean instantaneous area (upper right), mean cumulative area (lower left), and mean total excursion (lower right). Error bars on the cumulative-area and excursion panels indicate 95% confidence intervals. Zero-contact hips were retained in each group.

Including zero-contact hips, mean cumulative cup contact area was zero in hips with no overhang, 2.2 mm² (95% CI, 0–6.8) with AP only, 2.7 mm² (0.2–6.6) with ML only, and 13.5 mm² (9.0–18.3) with overhang in both directions. Mean total excursion was zero, 0.8 mm (0– 2.4), 0.8 mm (0.2–1.8), and 5.8 mm (4.0–7.7) in those groups, respectively. The overall comparisons across the four groups were significant for contact occurrence, cumulative area, peak instantaneous area, and total excursion (all p < 0.001 and q < 0.001). The group with overhang in both directions had greater values than the other groups for all four outcomes (all q ≤ 0.002). However, comparisons among no overhang, AP-only, and ML-only groups were not significant (all q ≥ 0.479).

Signed axial and sagittal cup prominence averaged 0.9 ± 1.6 mm and −0.2 ± 1.1 mm, respectively. Positive axial prominence was detected in 91 hips (70.0%), and positive sagittal prominence in 61 hips (46.9%). During gait, cup contact occurred in 36 of 91 hips with positive axial prominence (39.6%) and 11 of 39 hips without positive axial prominence (28.2%). Axial-group differences in occurrence, cumulative area, peak area, and excursion were not significant (all p > 0.050). For the sagittal definition, cup contact occurred in 35 of 61 hips with positive prominence (57.4%) and 12 of 69 hips without positive prominence (17.4%). All four sagittal-group comparisons were significant (all q < 0.001).

### 3.6 Femoral offset comparison

In the 47 hips in the stem offset analysis, cup contact and mean instantaneous areas peaked near mid-gait for all three stem offsets. Near these peaks, 135KHO had lower mean cup contact area (p = 0.090) and higher mean femoral-head contact area than 135Std (p = 0.038) (Fig. 10). Mean cumulative cup area was 20.9 mm² (95% CI, 15.3–26.5) with 135Std, 17.4 mm² (12.3–22.6) with 135KHO, and 19.6 mm² (14.5–24.6) with 135SN. Corresponding mean head areas were 21.5 mm² (16.3–27.9), 25.3 mm² (20.3–30.9), and 19.7 mm² (14.2–26.0), respectively. Compared with 135Std, 135KHO had lower cumulative cup area (mean difference, −3.5 mm²; p = 0.006), whereas the increase in cumulative femoral-head area was not statistically significant (p = 0.079). Mean cup tendon excursion was 8.7 ± 5.5 mm, 8.1 ± 6.3 mm, and 9.2 ± 6.0 mm for 135Std, 135KHO, and 135SN, respectively, with no significant overall difference (p = 0.151). Corresponding head excursion was 3.3 ± 2.3 mm, 4.1 ± 2.0 mm, and 2.9 ± 2.3 mm. Head excursion was lower with 135SN than 135Std (p = 0.044) and greater with 135KHO than 135SN (p = 0.006). The remaining primary pairwise comparisons were not significant after correction (all p ≥ 0.079).

**Fig. 10.**
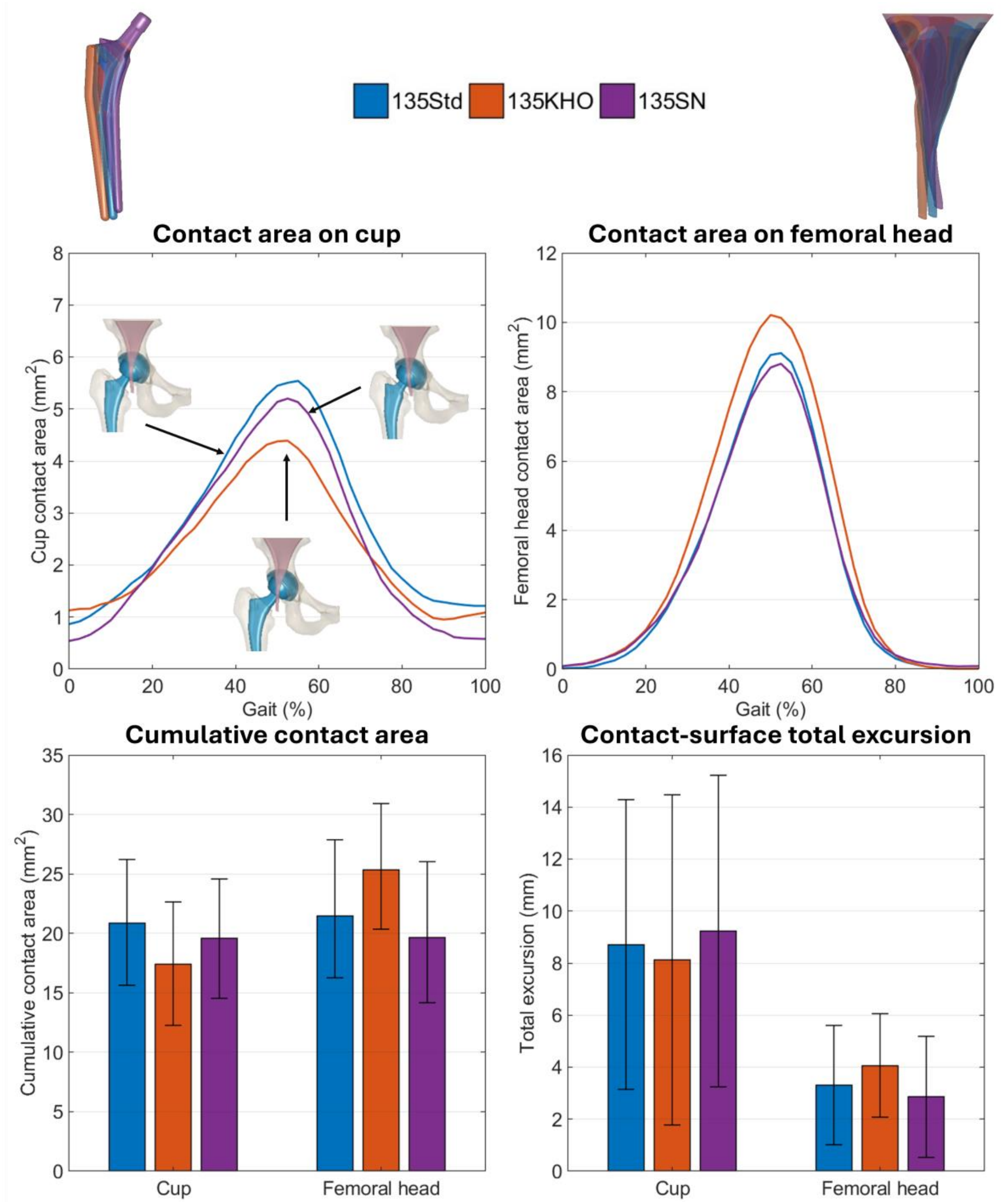
Exploratory femoral stem comparison during gait in 47 hips from 33 specimens selected for cup contact with the standard reconstruction. Upper panels show smoothed mean instantaneous cup (left) and femoral-head (right) contact area. Lower panels show mean cumulative area (left; error bars, 95% hip-bootstrap confidence intervals) and mean total excursion (right; error bars, standard deviations). Blue, orange, and purple denote 135Std, 135KHO, and 135SN. The same 47 hips were retained for every configuration and interface, including zero-contact outcomes. Insets illustrate component configurations and representative model assemblies.

## 4. Discussion

This study identified distinct patterns of iliopsoas contact and excursion across 130 virtually reconstructed hips. Femoral-head contact was more frequent than cup contact, whereas excursion was greater relative to the cup among hips with contact. Native morphology and implant geometry were associated with area and excursion, while cup overhang was positively associated with cup contact, supporting the study hypotheses. Cups with overhang in both AP and ML directions together had the highest frequency of cup contact. In the subset of 47 hips with iliopsoas contact with the standard offset stem, the high offset stem had lower cumulative cup area than standard offset, with a nonsignificant increase in cumulative femoral-head contact area. These findings show why reconstruction should be evaluated across both cup and femur contacting interfaces and during dynamic activities.

The increase in cup and head contact area during extension agrees qualitatively with posture-dependent iliopsoas loading in cadaveric experiments. Yoshio et al. (2002) reported higher femoral-head pressure at lower flexion angles, with the greatest pressure at neutral. Pressure and contact area are different quantities, so this agreement provides context rather than validation. During gait, mean contact area peaked near mid-cycle (large extension with large external rotation) at both implant interfaces, and more hips had psoas contact with the implants than during extension. The extension task alone therefore did not capture all modeled interactions. This supports assessment across multiple activities, consistent with the position-dependent iliopsoas pressures observed in cadaveric THAs (Tamaki et al., 2023). In contrast to cup–psoas contact, pelvic–psoas contact occurred in all hips during both motions, consistent with the contact observed at the iliopubic eminence in our previous native-hip models (Han et al., 2026a). The different excursion patterns may partly reflect the motion of each contacted surface. The prosthetic head and muscle insertion at the lesser trochanter follow femoral motion, whereas the cup remains fixed to the pelvis. This shared motion can reduce muscle displacement relative to the head and may help explain its lower excursion despite more frequent contact. Tendon excursion on the cup was predominantly in the SI direction, whereas head excursion was predominantly ML. These excursions quantify local muscle movement relative to the contacted surface rather than elongation of the whole tendon. Because wrapping around the head contributes to the hip flexion moment arm (Audenaert et al., 2019), contact alone does not establish harmful impingement. Interpreting its clinical importance requires local loading and tissue deformation to be assessed alongside symptoms in clinical patients. Clinical assessment has included activity-related groin pain and the response to image-guided iliopsoas bursal injection (Nunley et al., 2010). Modeled contact should therefore be related to clinical findings before it is used to estimate clinical risk.

The feature correlations indicate that component geometry should be interpreted relative to the native joint. Maximum AP cup overhang had the strongest correlations to psoas contact (ρ = 0.47–0.50), consistent with greater anterior exposure along the iliopsoas path. Greater cup anteversion relative to the native acetabulum was associated with less cup contact area and excursion during gait, potentially through improved anterior coverage. This interpretation aligns with the association between native-to-component version differences and CT-derived muscle–cup overlap (Park et al., 2016). Relative component size may influence exposure for the same reason: a larger cup relative to the native acetabulum may extend further into the muscle path. The positive association with cup diameter relative to native head diameter is therefore consistent with the clinical association between cup-to-native-head diameter ratio and iliopsoas symptoms (Buller et al., 2021).

Greater stem-neck version and inclination and smaller implanted femoral offset were associated with greater cup contact area and excursion. These features can change the distal attachment position and the muscle path around the reconstructed joint. A similar directional pattern was observed in native hips, where greater anteversion and neck–shaft angle and smaller offset accompanied higher peak tendon velocity (Audenaert et al., 2020). These findings concern different outcomes, but both suggest that the femoral side influences the tissue path. Cadaveric THAs showed lower iliopsoas pressure with reduced stem anteversion and higher pressure for the greater-offset than the lower-offset configuration at 20° extension (Tamaki et al., 2023). These results address different quantities: Tamaki et al. measured local pressure, whereas our analysis measured contact area and muscle travel. A smaller footprint does not necessarily imply lower pressure. In addition, our comparison across different hips cannot isolate the effect of changing offset within one hip.

At the femoral head, prosthetic diameter relative to native head diameter showed some of the strongest associations with contact area and excursion (ρ = 0.45–0.52). Heads closer to native diameter may provide a broader wrapping surface, consistent with the influence of head geometry on wrapping and flexion moment arms (Audenaert et al., 2019). All prosthetic heads in this study were smaller than their native heads based on cup sizing, so this association does not establish an isolated head-size effect. The landmark associations suggest that the surrounding anatomy also shapes the muscle path. A posterior AIIS was associated with greater head contact area and excursion (ρ = −0.50 to −0.46), while a medial AIIS was associated with greater cup interaction and a superior lesser trochanter with greater head interaction. These relationships may reflect differences in the anterior muscle corridor and insertion trajectory. Cadaveric dissections describe variable iliopsoas insertion footprints on the lesser trochanter (Gómez-Hoyos et al., 2015). A more superior lesser trochanter position was also associated with greater head-relative SI excursion during rotation in our previous native-hip study (Han et al., 2026a). Shallower acetabula and greater absolute cup anteversion may influence femoral head exposure, although these proposed geometric mechanisms remain unverified.

The overhang-group analysis further showed the value of considering AP and ML prominence together. Cup contact occurred most frequently with combined anterior and lateral overhang (61.3%, compared with 14.3% for AP-only and 16.7% for ML-only overhang), and this group had greater cumulative area and excursion than either single-direction group (all q ≤ 0.002). All six contacting hips without AP overhang had ML overhang, demonstrating why AP assessment alone can miss relevant cup prominence. These findings complement clinical associations between anterior overhang and iliopsoas symptoms (Buller et al., 2021; Park et al., 2023; Baujard et al., 2024). Nevertheless, 72 of 119 hips with overhang in at least one direction did not contact the cup, so prominence alone did not determine contact. None of the 11 hips with neither AP nor ML overhang contacted the cup. This absence of regional prominence may be a candidate geometric marker of lower contact likelihood, but its value for identifying patients at low risk of symptomatic impingement requires clinical validation.

CT-based axial and sagittal prominence has been evaluated in symptomatic patients to inform treatment selection (Carbonell-Rosell et al., 2022). The central-plane analysis provided a separate comparison with clinical protrusion measures. Positive sagittal prominence was associated with greater cup interaction, whereas axial-group differences were not significant. No hip reached the thresholds reported by Ueno et al. (2018): axial ≥12 mm or sagittal ≥4 mm, compared with observed maxima of 6.6 and 2.4 mm. These relatively small protrusions are consistent with the containment aims of the anatomy-constrained best-fit workflow. The absence of larger central-plane protrusions also limits evaluation of the overhang–contact relationship across the range encountered clinically.

The stem offset comparison showed different contact patterns among femoral configurations with unchanged cup geometry. With high offset stems, cumulative cup area was lower than with standard offset stems in 36 of 47 hips (76.6%), with a mean reduction of 3.5 mm². Increasing stem offset by 7 mm while retaining head–cup concentricity repositioned the femur and distal attachment relative to the fixed pelvis and cup. In these models, the larger offset potentially redirected the muscle away from part of the anterior cup rim. This change could reduce the cup surface swept into contact during gait without altering cup overhang. The 135SN response was less consistent. Cup area was lower than with 135Std in 31 of 47 hips (66.0%), but the mean difference was not significant. Mean cup excursion was slightly greater despite a smaller mean footprint, although cup excursion did not differ significantly among designs. Reducing both offset and height changes the transverse and axial position of the distal attachment, so the SN response cannot be interpreted as the reverse of the KHO offset change. The reduction in stem-local neck height with 135SN also altered reconstructed limb position and the leg length, which is associated with the iliopsoas tendinopathy (Park et al., 2023). These results suggest that changing femoral geometry may redistribute contact and tissue travel across interfaces, while the proposed mechanisms require controlled testing.

Several limitations affect interpretation. First, the iliacus-derived volume represented the peri-acetabular unit rather than the complete lumbar psoas. Active contraction and subject-specific physiological preload were not represented, although iliacus and psoas activity occurs during locomotion (Andersson et al., 1997). Capsular constraints were also omitted, despite experimental evidence that capsular resection alters subtendinous pressure (Benes et al., 2025). Second, rigid surfaces and frictionless contact simplified the interfaces, and liners and contact with the remaining native femur were excluded. Third, the pelvis was fixed, and one patient-derived gait waveform was applied to all hips, limiting assessment of individual movement. Pelvic tilt varies between individuals and postures in THA candidates (Pierrepont et al., 2017), and these variations were not represented. Finally, no matched native-versus-implanted comparison was performed, so the study cannot quantify how much THA changed each hip’s original contact pattern.

In conclusion, iliopsoas contact and excursion in 130 virtually reconstructed hips varied between interfaces and motions and were associated with native anatomy and implant geometry. Femoral-head contact was more frequent, whereas cup-relative excursion was greater. Joint assessment of AP and ML overhang distinguished cup-contact patterns, with no gait cup contact in the 11 hips with neither direction positive. The design comparison showed lower cumulative cup contact area with 135KHO than 135Std, but the cup and head did not respond uniformly to the alternative configurations. These findings support evaluating both the acetabular and femoral components when assessing iliopsoas contact during hip motion after THA. However, clinical validation is needed before the geometric and contact measures can guide reconstruction.

